# Arthrocolin B alleviates obesity by enhancing AMPK mediated lipolysis and fatty acid β–oxidation

**DOI:** 10.64898/2026.12.07.771940

**Authors:** Jinglan Yang, Rui Huang, Yueting Lai, Yanze Li, Ziyin Guo, Xiaoru Jin, Wenjia Lin, Tingting Zhang, Yanan Huo, Qihan Zhao, Xuemei Niu, Guang Cao, Xu Ji

## Abstract

Obesity is a global public health crisis that predisposes individuals to metabolic disorders including type 2 diabetes mellitus, nonalcoholic fatty liver disease (NAFLD), and cardiovascular disease. Current pharmacological interventions remain limited by gastrointestinal side effects and modest long–term efficacy. Here, we investigate the anti–obesity effects and underlying mechanisms of arthrocolin B, a fluorescein–like multiarylmethane bearing an anthracene skeleton produced by engineered *Escherichia coli*. In high–fat diet (HFD)–induced obese C57BL/6J mice, oral administration of arthrocolin B (15, 25, or 35 mg/kg) for 30 days significantly reduced body weight gain and serum lipid levels without affecting food or water intake, and improved glucose homeostasis and insulin sensitivity, with high–dose arthrocolin B achieving effects comparable to the positive control orlistat. Arthrocolin B decreased the mass of subcutaneous (iWAT) and visceral (eWAT, mWAT, pWAT) adipose depots, reduced adipocyte size, and alleviated hepatic steatosis, reducing liver weight, lipid droplet accumulation, and inflammatory infiltration. In mature 3T3 – L1 adipocytes, arthrocolin B diminished intracellular lipid droplets and triglyceride content without cytotoxicity while increasing extracellular non – esterified fatty acid and glycerol release, indicating enhanced lipolysis. Mechanistically, arthrocolin B upregulated ATGL protein expression and *Mgl* mRNA transcription, downregulated *Plin1* and *Lpl* mRNA levels, and increased inhibitory phosphorylation of HSL at Ser565, consistent with controlled basal lipolysis rather than unrestrained hormone–stimulated lipolysis. Arthrocolin B activated the LKB1–AMPK axis (increased p–LKB1 Ser428 and p– AMPK Thr172) and upregulated PPARα, PGC–1α, and CPT1A expression, promoting mitochondrial fatty acid β–oxidation, accompanied by increased intracellular ATP, reduced *Acsl1* mRNA expression, and reciprocal regulation of *Acox1*/*Acox2*. Collectively, these findings demonstrate that arthrocolin B alleviates obesity by activating AMPK – dependent reprogramming of adipocyte lipid metabolism— enhancing basal lipolysis, suppressing lipid uptake, and augmenting fatty acid β – oxidation—positioning it as a promising lead compound for the treatment of obesity, insulin resistance, and NAFLD.

## 1. Introduction

Obesity has become a global public health crisis and predisposes individuals to a cluster of metabolic disorders, including type 2 diabetes mellitus (T2DM), nonalcoholic fatty liver disease (NAFLD), dyslipidemia, and cardiovascular disease [1, 2]. Pathological expansion of white adipose tissue (WAT), driven by adipocyte hyperplasia (increased cell number) and hypertrophy (increased cell size), is a central node in obesity – associated metabolic dysfunction [3]. Enlarged adipocytes exhibit altered secretory profiles, promote chronic low–grade inflammation, and release excessive free fatty acids (FFAs) into the circulation, thereby exacerbating hepatic steatosis and systemic insulin resistance [4, 5]. Consequently, therapeutic strategies that simultaneously limit adipose tissue expansion, enhance lipid catabolism, and restore insulin sensitivity are highly desirable. Current pharmacological interventions for obesity remain limited; clinically available drugs are associated with undesirable gastrointestinal side effects and only modest long–term efficacy [6–9]. Therefore, the discovery of novel agents—particularly those derived from bioactive natural or semisynthetic scaffolds—that can safely modulate adipose lipid metabolism remains an urgent unmet need.

Adipose lipid metabolism comprises lipogenesis and lipolysis. Lipogenesis converts excess nutrients into triglycerides, which are stored in lipid droplets. Lipolysis hydrolyzes stored triglycerides into glycerol and FFAs for use by other tissues. Under conditions such as fasting, exercise, or catecholamine stimulation, the cAMP–PKA signaling pathway is activated and initiates sequential triglyceride hydrolysis within adipocytes. Adipose triglyceride lipase (ATGL) initiates lipolysis by hydrolyzing triglycerides to diglycerides and one FFA. Activated hormone–sensitive lipase (HSL) then hydrolyzes diglycerides, and monoacylglycerol lipase (MGL) completes the process by hydrolyzing monoglycerides to glycerol and one FFA [10, 11].

AMP–activated protein kinase (AMPK) is a master energy sensor that governs the switch from anabolic to catabolic metabolism. Upon activation, AMPK promotes basal lipolysis by upregulating ATGL and MGL expression and increasing HSL phosphorylation, thereby reprogramming adipocyte lipid metabolism toward oxidation rather than storage [12–14].

FFAs produced by lipolysis are released into the blood and transported to active tissues [15], where they are activated to acyl – CoA within cells [16]. Through the carnitine shuttle system, they enter the mitochondrial matrix and undergo β–oxidation to generate abundant acetyl–CoA. Acetyl–CoA then enters the tricarboxylic acid cycle and is completely oxidized to CO₂, releasing NADH and FADH₂, which drive ATP generation via oxidative phosphorylation [17]. Peroxisomal and mitochondrial fatty acid β–oxidation coexist and cooperate. Peroxisomal β–oxidation primarily processes very–long–chain fatty acids, branched–chain fatty acids, and certain specialized lipids; it does not directly produce ATP but instead generates heat and H₂O₂ [18, 19].

Arthrocolin B is a fluorescein–like multiarylmethane with a polyaromatic carbon core and an anthracene skeleton; it is produced by fermentation of the engineered *E. coli* strain E_BL21_ – FPP – 276 fed with toluquinol. Previous studies have shown that arthrocolin B and its homologues strongly inhibit various human cancer cell lines, including paclitaxel – resistant A549 cells, as well as methicillin – resistant *Staphylococcus aureus* [20, 21]. They also induce mitochondrial dysfunction in fluconazole–resistant *Candida albicans*, thereby restoring its sensitivity to fluconazole, and exert potent anti – *Pseudomonas aeruginosa* effects by disrupting metabolic homeostasis and structural integrity [22, 23]. In addition, our previous study demonstrated that arthrocolin B inhibits preadipocyte differentiation into mature adipocytes by downregulating key adipogenic factors, blocking mitotic clonal expansion (MCE), modulating the p53, AKT, and ERK signaling pathways, and promoting CPT1A expression [24]. However, the effect of arthrocolin B on obesity and its underlying mechanisms remain unclear. Therefore, in this study, we examined the anti– obesity effect of arthrocolin B in HFD– induced obese mice and elucidated its molecular mechanisms.

## 2. Materials and Methods

### 2.1 Chemicals and Reagents

Arthrocolin B was donated by Professor Xuemei Niu. Oil red O powder, dexamethasone (DEX) and 3–isobutyl–1–methylxanthine (IBMX) were purchased from Sigma Aldrich (St. Louis, MO, USA). Insulin and CCK–8 Kit were purchased from Solarbio (Beijing, China). The Enhanced ATP Assay Kit was purchased from Beyotime (Shanghai, China). The assay kits of total – cholesterol (T – CHO), triacylglycerol (TG), high density lipid cholesterol (HDL – C), low density lipid cholesterol (LDL–C), non–esterified fatty acid (NEFA) and glycerol were purchased from Nanjing Jiancheng Bioengineering Institute (Nanjing, China). Primary rabbit antibodies against p – LKB1 (Ser428), LKB1, p – HSL (Ser565) and HSL were purchased from Cell Signaling Technology (Danvers, MA, USA). Primary antibodies against CPT1A, AMPKα, ATGL, and β – tubulin were purchased from Proteintech (Wuhan, China). Anti–PGC–1α antibody was purchased from HUABIO (Hangzhou, China). Anti–PPARα antibody was purchased from Santa Cruz Biotechnology (Dallas, TX, USA). Anti p–AMPKα (Thr183/172) was purchased from ABclonal Technology (Wuhan, China). Rabbit anti mouse IgG secondary antibody was purchased from Invitrogen (California, USA).

### 2.2 Animal Experiments

Laboratory animals were housed and maintained in accordance with the guidelines of the Animal Care and Use Committee of Yunnan University (approval no. YNU20251219). Mice were housed under a 12–hour light/dark cycle in a temperature–controlled (23 ± 3°C) and humidity – controlled (50 ± 10%) environment with a ventilation system. Six – week – old male C57BL/6J mice were obtained from the Laboratory Animal Center of Yunnan University. Following a one – week acclimatization period, mice were fed a high–fat diet (HFD; 60% fat, 20% protein, 20% carbohydrate; Research Diets, D12492) supplemented with 15% (w/v) fructose in drinking water to induce and maintain obesity. After 8 weeks of HFD feeding, the obese mice received intragastric administration of arthrocolin B at low (15 mg/kg), medium (25 mg/kg), or high (35 mg/kg) doses, or the positive control drug orlistat (50 mg/kg), for an additional 30 days. As a negative control, age–matched male C57BL/6J mice were fed a normal diet and water for the same duration. The body weight of mice in the different groups was measured every 5 days. Food intake and water intake were also measured every 5 days. Arthrocolin B was completely dissolved in 5% DMSO, 30% PEG300, and 65% corn oil. Orlistat was completely dissolved in 0.9% NaCl with immediate sonication. The intragastric administration volume was 0.1 mL per 10 g body weight, administered once daily. At the end of the treatment period, mice were euthanized, and serum and adipose tissues, including inguinal white adipose tissue (iWAT), epididymal white adipose tissue (eWAT), mesenteric white adipose tissue (mWAT), and perirenal white adipose tissue (pWAT), were collected for subsequent experiments.

### 2.3 Serum Lipid Measurement

Serum levels of T – CHO, TG, HDL – C, and LDL – C were measured using commercial assay kits according to the manufacturer’s protocols.

### 2.4 Tissue Collection, Weighing, and Histological Analysis

Inguinal white adipose tissue (iWAT), epididymal white adipose tissue (eWAT), and liver were dissected from mice and fixed in 4% paraformaldehyde. The fixed tissues were embedded in paraffin, sectioned at 5 μm thickness, and stained with hematoxylin and eosin (H&E). Stained sections were examined under a microscope (NE910, NEXCOPE, Ningbo, China).

### 2.5 Glucose tolerance test (GTT) and insulin tolerance test (ITT)

On Day 23 of intragastric gavage, mice were starved 16 h and intraperitoneally injected with 2 g/kg glucose for glucose tolerance test (GTT). Five days later, mice were starved for 6 h and intraperitoneally injected with 1 unit/kg insulin (Insulin Aspart 30 Injection, Novo Nordisk; Denmark) for insulin tolerance test (ITT). Blood glucose was measured using a glucometer (OneTouch Verio, Shanghai) via tail tip sampling at 0, 15, 30, 60, 90, and 120 minutes after glucose or insulin administration.

### 2.6 Cell culture, differentiation, and treatment

Mouse 3T3–L1 preadipocytes were purchased from the American Type Culture Collection (ATCC) (Manassas, VA, USA). The cells were cultured in Dulbecco’s modified Eagle medium (DMEM) supplemented with 10% newborn calf serum and 1% penicillin/streptomycin at 37℃ in a 5% CO_2_ atmosphere. The methods of 3T3 – L1 preadipocytes differentiation is described as before [24]. In brief, when cells reached 100% confluence, they were starved for 2 days, then treated with DMEM complete medium containing 10% fetal bovine serum (FBS) and MDI cocktail (500 μM IBMX, 0.25 μM dexamethasone, and 10 μg/mL insulin) for 3 days and DMEM complete medium containing 10% FBS and 10 μg/mL insulin for another 4 days until the 3T3–L1 preadipocytes successfully differentiated into mature adipocytes. Thereafter, the cells were treated with different concentrations of arthrocolin B for 48 hours.

### 2.7 CCK–8 assay

3T3–L1 preadipocytes were differentiated into mature adipocytes. After that, cells were seeded into 96–well plates at a density of 5×10³ cells/well and incubated for 24 h. The cells were then treated with various concentrations of the arthrocolin B for another 24 h. Cell viability was assessed using a CCK–8 assay kit (Solarbio, China) according to the manufacturer’s instructions.

### 2.8 Oil Red O Staining

Following arthrocolin B treatment, cells were washed twice with cold PBS, then fixed in 10% formaldehyde for 30 min and permeabilized with 60% isopropanol for 30 s. After staining with 60% Oil Red O working solution for 10 min at room temperature, cells were sharked and rinsed four times with distilled water and imaged using an optical microscope (Olympus, Tokyo, Japan) equipped with a digital camera. After the observation is over, Oil Red O dye was eluted from lipid droplets with 100% isopropanol and quantified spectrophotometrically (SpectraMax M2, Molecular Devices, San Jose, CA, USA) at 510 nm.

After the Experimental period, mice were sacrificed and liver tissues were harvested. Frozen liver sections were fixed, stained with Oil Red O, differentiated, counterstained with hematoxylin, mounted, and observed microscopically.

### 2.9 Analysis of NEFA and Glycerol Release

Following a 7–day induction, the mature adipocytes were treated with different concentrations of arthrocolin B for an additional 48 h. To assess lipolytic activity, the supernatant from the cell–culture medium were collected and quantified by the non–esterified free fatty acids assay kits and glycerol assay kits (Nanjing, China).

### 2.10 Quantitative Real–Time PCR (RT–qPCR) Analysis

Total RNA was extracted using TRIzol reagent (Invitrogen, Carlsbad, USA) according to the kit instructions. RNA concentration was measured with a QuickDrop spectrophotometer (Molecular Devices, Shanghai, China). Then, 5 μg of total RNA was reverse transcribed into cDNA using first strand DNA synthesis kit (takara) based on the kit instructions. Gene expression of *Lpl*, *Plin1*, *Acox1*, *Acox2*, *Acsl1*, and *Mgl* were determined by qRT–PCR using SYBR Green on a QuantStudio 3 Real–Time PCR System (Applied Biosystems, Thermo Fisher Scientific, USA). The data was calculated using the 2^− Δ Δ Ct^ method with 18S rRNA as the internal control. All designed primer sequences were synthesized by Tsingke Biotech (Beijing, China) and listed in Table 1.

**Table 1.**
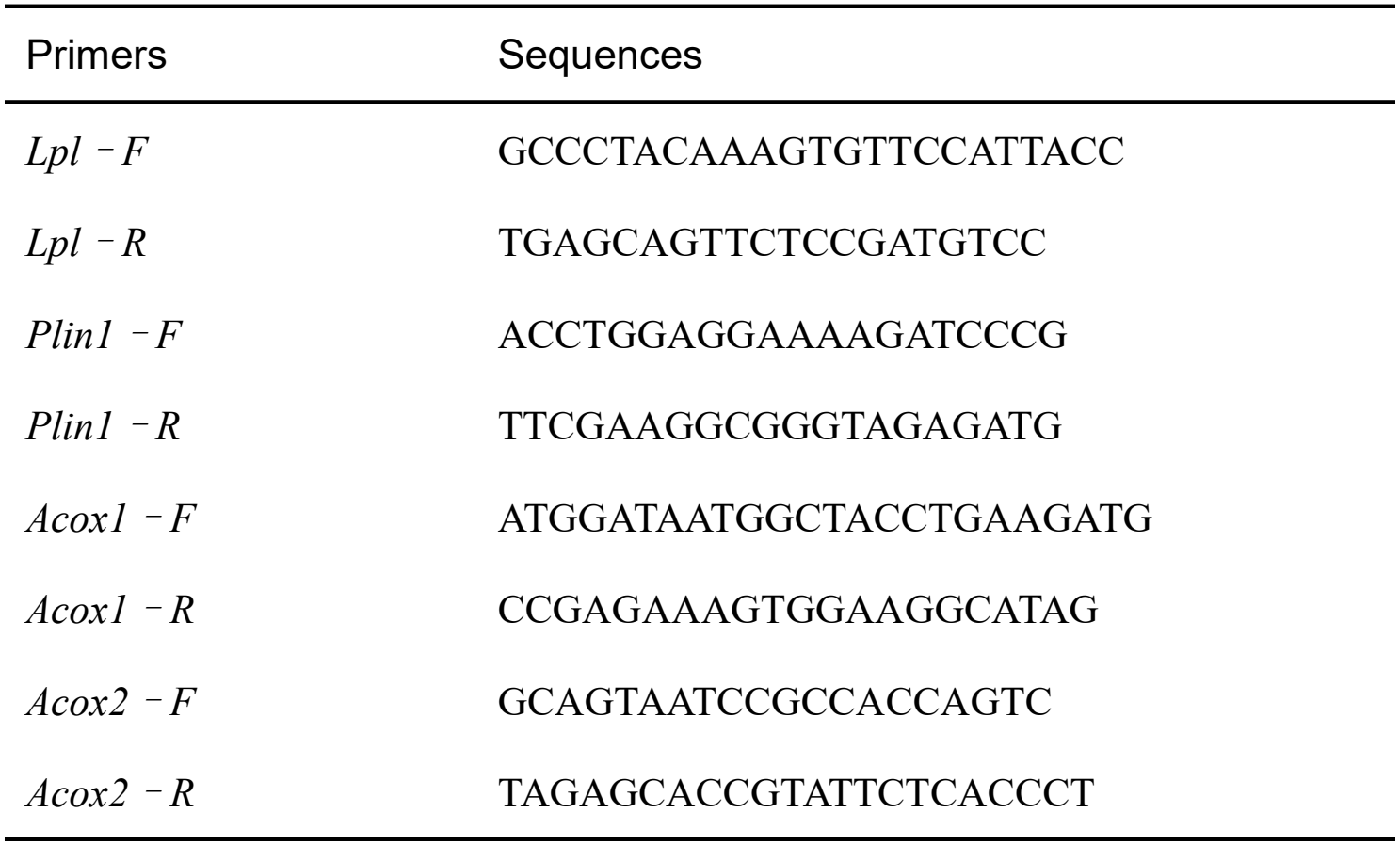
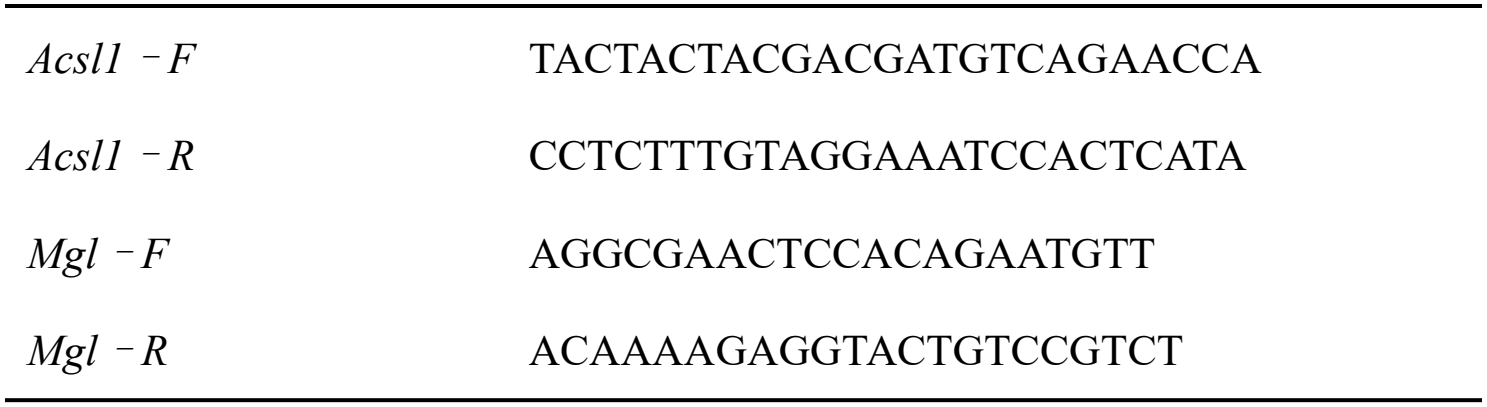
Primers used in this study.

### 2.11 Protein Extraction and Western Blot analysis

Cells were harvested and kept on ice during protein extraction to prevent degradation. After washing with cold PBS, total protein lysates were collected using RIPA lysis buffer supplemented with protease and phosphatase inhibitors. After epididymal eWAT collection, 200 μL of RIPA lysis buffer was added per 100 mg tissue, followed by thorough homogenization and lysis.

The lysate was sonicated for 15 s (5 s on, 5 s off) and centrifuged at 4 °C and 10000 × g for 10 min. After collecting the supernatant, protein concentration was determined with a BCA protein assay kit (Thermo Scientific, USA). The protein samples were denatured by heating at 100 °C for 10 min. After separation by SDS– PAGE, proteins were electro – transferred to 0.45 μm PVDF membranes (Merck Millipore, Burlington, VT, USA). Membranes were blocked with 5% (w/v) skim milk at room temperature to prevent non – specific binding, then incubated with primary antibody overnight at 4 °C. The next day, the membrane was washed three times with TBST and incubated with the secondary antibody for 1 hour. Protein bands were then visualized using enhanced chemiluminescence reagent and imaged with the Tanon 5200 Multi imaging system (Shanghai, China). The relative protein expression was determined by quantification of the intensity of the bands in the WB images using image J software with β–tubulin as internal control.

### 2.12 Statistical Analysis

Statistical analysis was performed using GraphPad Prism 9.5 software and the statistical significance of the differences between the indicated groups were determined by one–way analysis of variance (one–way ANOVA) with Tukey’s multiple comparison test. All data are presented as the mean ± standard error (mean ± SEM) or Median from three independent experiments. The sample size (n) in each experiment is mentioned in the figure legends. *p* < 0.05 was considered statistically significant.

## 3. Results

### 3.1 Arthrocolin B treatment reduces body weight and serum lipid levels in HFD– induced obese mice

To investigate the anti–obesity effects of arthrocolin B, an obesity animal model was established by feeding male C57BL/6J mice a high–fat diet (HFD) for 8 weeks. At the time point, the body weight of HFD–fed mice reached approximately 40 g, which was markedly higher than that of normal diet (ND) – fed mice (∼25 g), indicating successful induction of obesity. Subsequently, the obese mice were orally administered different doses of arthrocolin B or orlistat via gavage for 30 days, as illustrated in Figure 1A. Following the 30–day treatment period, arthrocolin B significantly inhibited body weight gain in HFD – fed mice, with the high – dose (35 mg/kg) group exhibiting a weight–lowering effect comparable to that of orlistat (Figure 1B, E). Notably, the final body weight of mice treated with 35 mg/kg arthrocolin B and 50 mg/kg orlistat was lower than their initial body weight after the 30–day treatment (Figure 1F). However, neither arthrocolin B nor orlistat affected food or water intake (Figure 1C, D). These results demonstrate that arthrocolin B induces weight loss in HFD–induced obese mice without suppressing appetite. Furthermore, HFD markedly elevated serum lipid levels, including triglycerides (TG), total cholesterol (T–CHO), and low–density lipoprotein cholesterol (LDL – C), with the exception of high – density lipoprotein cholesterol (HDL – C), compared to ND (Figure 1G–J). Arthrocolin B treatment significantly reduced these elevated serum lipid levels in a dose–dependent manner in HFD–induced obese mice (Figure 1G, H, J), suggesting its potent role in regulating lipid metabolism.

**Figure 1.**
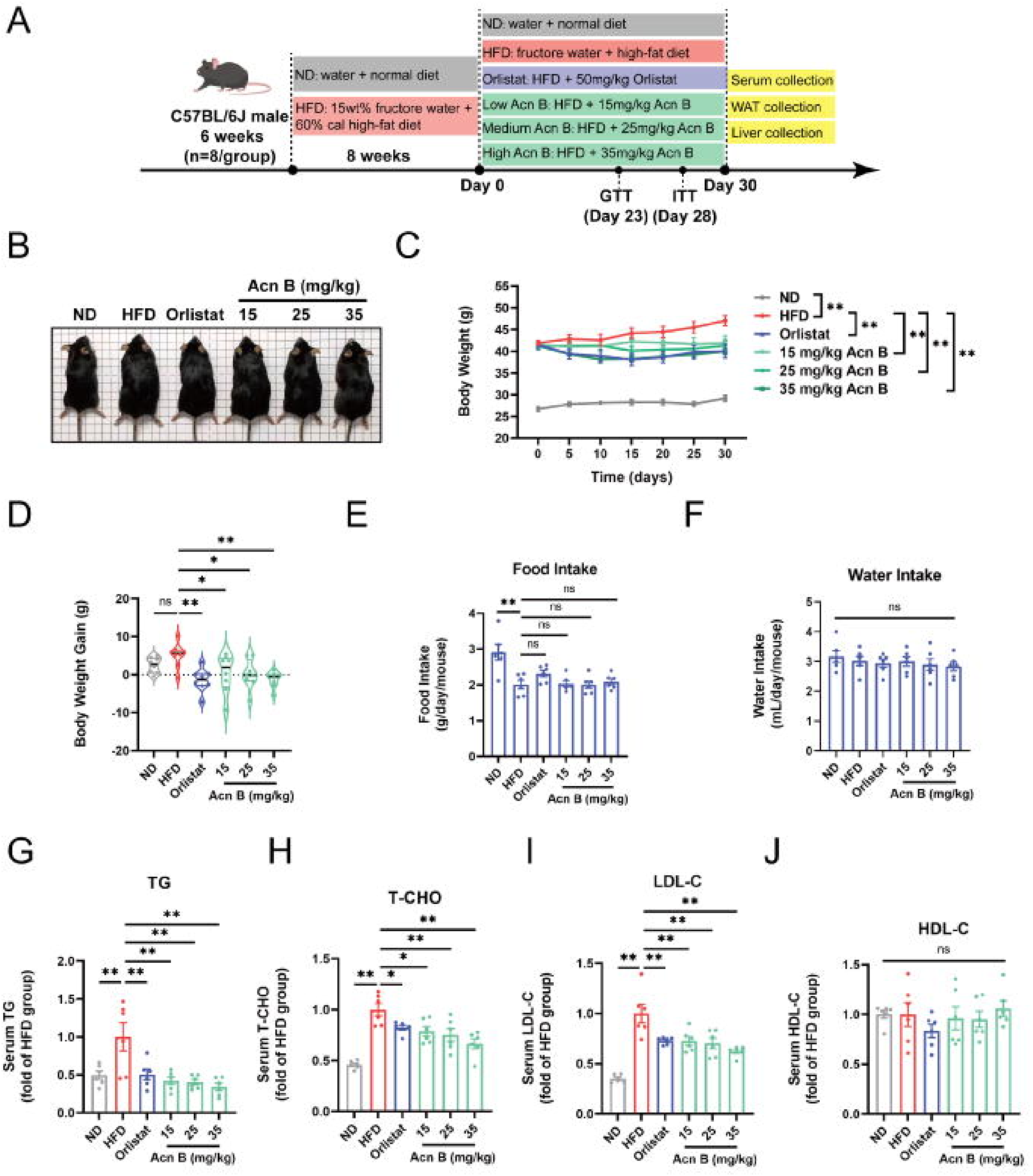
Arthrocolin B improves body weight and serum lipid parameters in HFD-induced obese mice. (A) Schematic of the animal experimental procedure. Six-week-old male C57BL/6J mice were fed a high-fat diet (HFD) for 8 weeks to induce obesity (body weight approximately 40 g). Mice were then randomly assigned to treatment groups (n = 8 per group) and received daily oral gavage of arthrocolin B (15, 25, or 35 mg/kg) or orlistat (50 mg/kg) for 30 days. At the end of treatment, blood, adipose tissue, and liver samples were collected for biochemical and molecular analyses. (B) Representative photographs of mice from each group. (C) Body weight over the 30-day treatment period. (D) Final body weight gain. (E, F) Food and water intake during treatment. (G–J) Serum concentrations of triglycerides (TG), total cholesterol (T-CHO), low-density lipoprotein cholesterol (LDL-C), and high-density lipoprotein cholesterol (HDL-C), respectively. Data are presented as the mean ± SEM (A–J, except E) or median (E), as appropriate (n = 8 mice per group). \**p* < 0.05 and *\*\*p* < 0.01 between the indicated groups; ns, not significant.

### 3.2 Arthrocolin B ameliorates glucose homeostasis and insulin resistance

Obesity is frequently accompanied by elevated blood glucose levels and insulin resistance. To determine whether arthrocolin B could ameliorate these metabolic disturbances, serum glucose levels and insulin sensitivity were assessed in obese mice following treatment with arthrocolin B or orlistat for 23 and 28 days, respectively. The results showed that blood glucose levels in the HFD group were significantly higher than those in the ND group throughout the 120–minute glucose tolerance test, with a slower rate of glucose clearance and a markedly increased area under the curve (AUC). In contrast, treatment with arthrocolin B or orlistat significantly reduced both blood glucose levels and AUC compared with the HFD group; notably, high–dose arthrocolin B decreased these parameters to levels nearly comparable to those of the ND group (Figure 2A, B). Similarly, in the insulin tolerance test, mice in the HFD group exhibited a blunted glucose response curve and an elevated AUC relative to the ND group. However, treatment with arthrocolin B or orlistat restored a robust glucose–lowering response to insulin and reduced the AUC to levels comparable to those observed in the ND group (Figure 2C, D). These results demonstrate that arthrocolin B ameliorates glucose homeostasis and effectively improves insulin sensitivity in obese mice.

**Figure 2.**
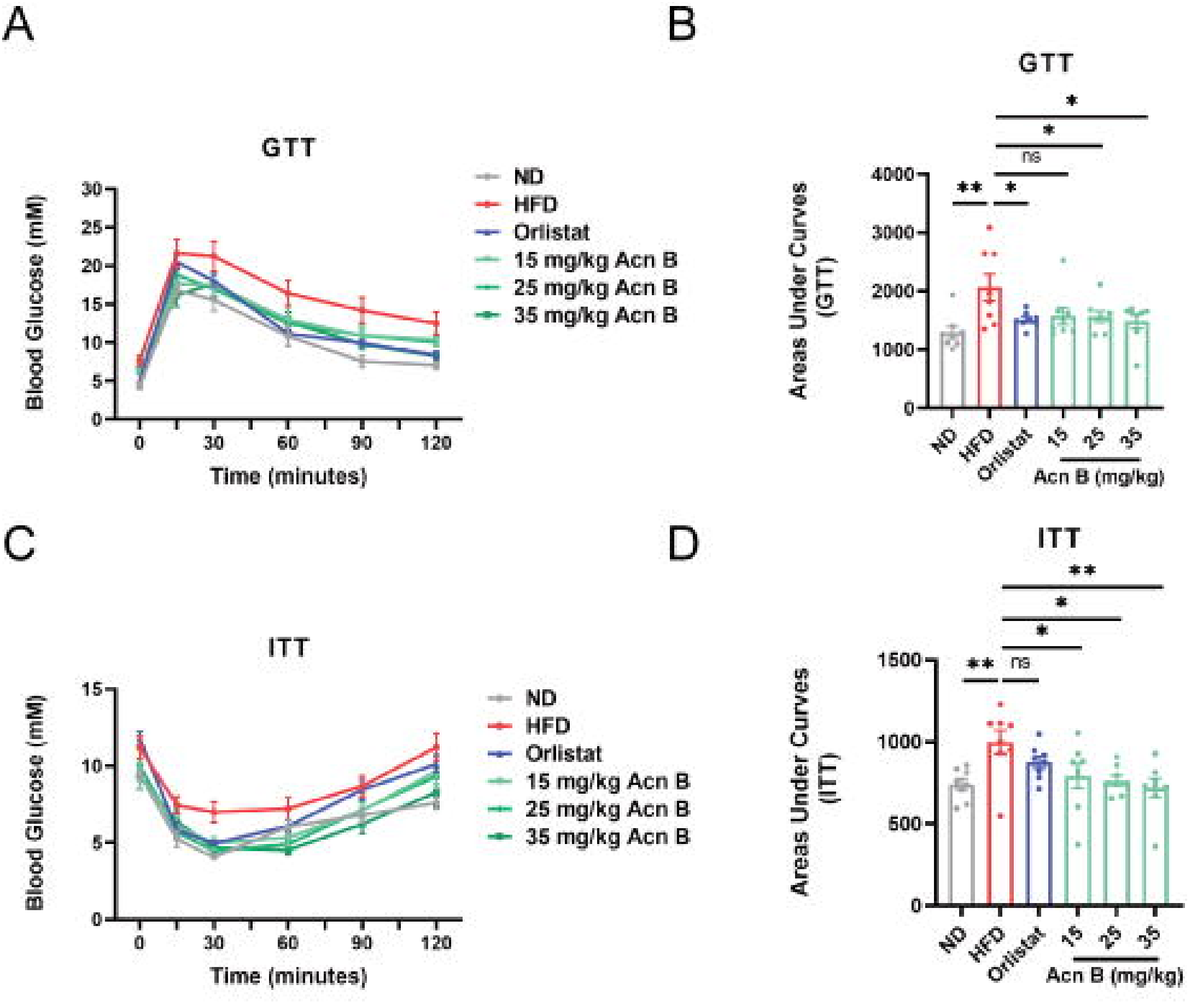
Arthrocolin B improves glucose tolerance and insulin sensitivity in HFD-induced obese mice. (A, B) Blood glucose concentrations during the glucose tolerance test (GTT) and the corresponding area under the curve (AUC), respectively. (C, D) Blood glucose concentrations during the insulin tolerance test (ITT) and the corresponding AUC, respectively. Data are presented as the mean ± SEM (n = 8 mice per group). \**p* < 0.05 and \*\**p* < 0.01 between the indicated groups; ns, not significant.

### 3.3 Arthrocolin B reduces adipose tissue mass and adipocyte size

Next, to determine whether the anti–obesity effect of arthrocolin B is attributable to its influence on adipose tissue, adipose tissues from various depots were collected, and their mass and adipocyte size were measured. As shown in Figure 3, mice fed an HFD exhibited significantly greater adipose tissue mass and larger adipocytes than those fed an ND. As expected, arthrocolin B treatment remarkably reduced the mass of both subcutaneous (iWAT) and visceral (eWAT, mWAT, and pWAT) adipose depots in HFD–induced mice (Figures 3A, 3B, and S1). Furthermore, arthrocolin B treatment also significantly diminished adipocyte size in iWAT and eWAT of HFD – fed mice (Figure 3D–G). Taken together, these findings indicate that arthrocolin B attenuates adipose tissue mass and adipocyte size.

**Figure 3.**
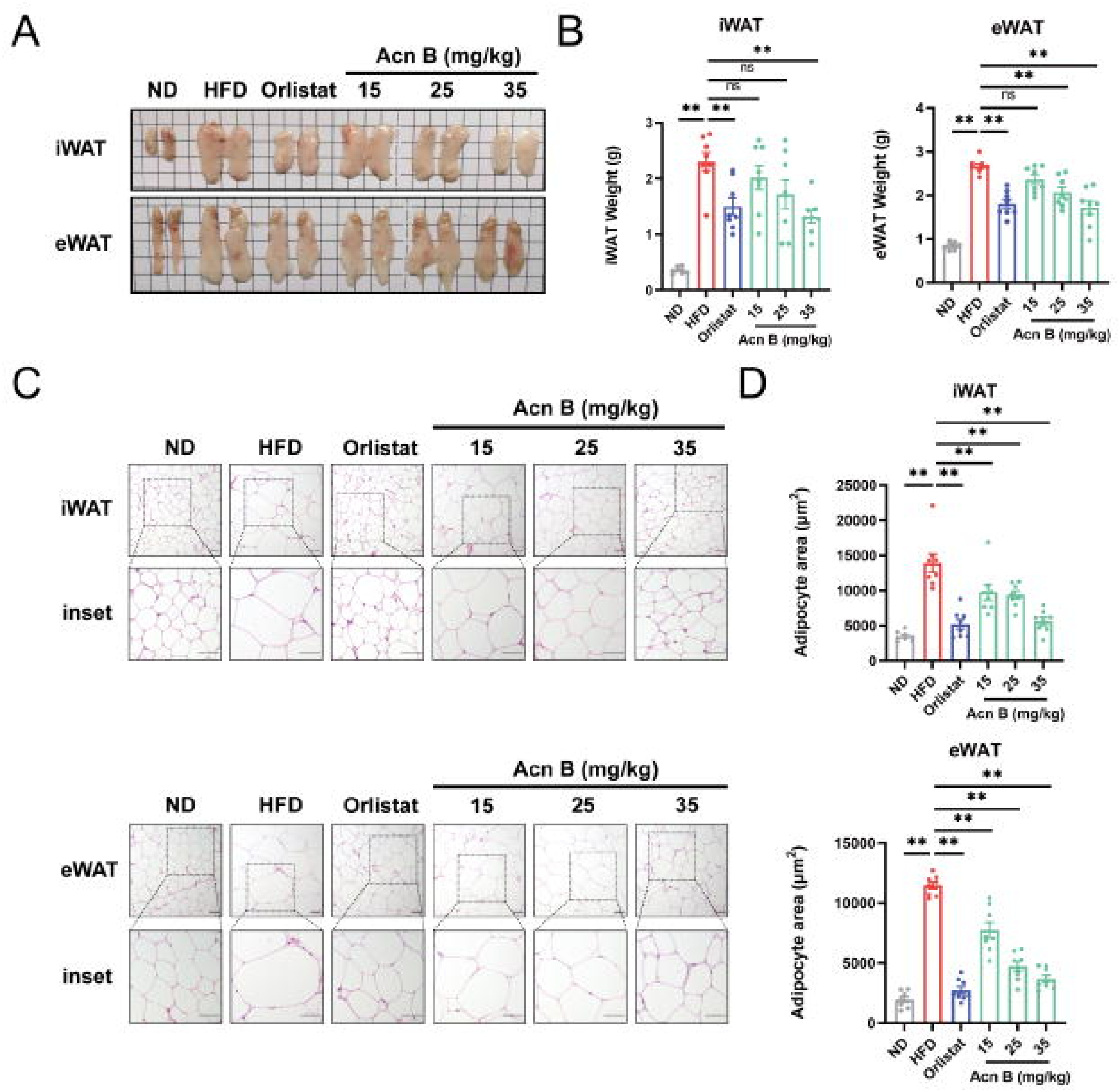
Arthrocolin B reduces adipose tissue mass and adipocyte size. (A) Representative photographs of inguinal white adipose tissue (iWAT) and epididymal white adipose tissue (eWAT). (B) iWAT and eWAT weights in each group. (C) Representative hematoxylin and eosin (H&E)-stained sections of iWAT and eWAT. (D) Quantification of adipocyte area. Scale bars = 50 μm. Data are presented as the mean ± SEM, as appropriate (n = 8 mice per group). \**p* < 0.05 and \*\**p* < 0.01 between the indicated groups; ns, not significant.

### 3.4 Arthrocolin B improves hepatic steatosis

Obesity is closely associated with hepatic steatosis. The liver weight of mice fed a high–fat diet (HFD) was significantly greater than that of mice fed a normal diet (ND). Furthermore, H&E staining revealed that livers from HFD – fed mice appeared pale yellow and swollen, exhibiting diffuse macrovesicular steatosis characterized by numerous round vacuoles of varying sizes. Concurrently, Oil Red O staining demonstrated abundant large orange – red lipid droplets in these livers (Figure 4). However, arthrocolin B treatment markedly decreased liver weight, reduced fat vacuolation, alleviated inflammatory infiltration, and diminished both the number and size of lipid droplets in HFD – fed mice in a dose – dependent manner. Notably, the therapeutic effect of high – dose arthrocolin B was comparable to that of orlistat treatment (Figure 4). These results indicate that arthrocolin B can reduce hepatic fat deposition and ameliorate the pathological phenotype of non – alcoholic fatty liver disease in obese mice.

**Figure 4.**
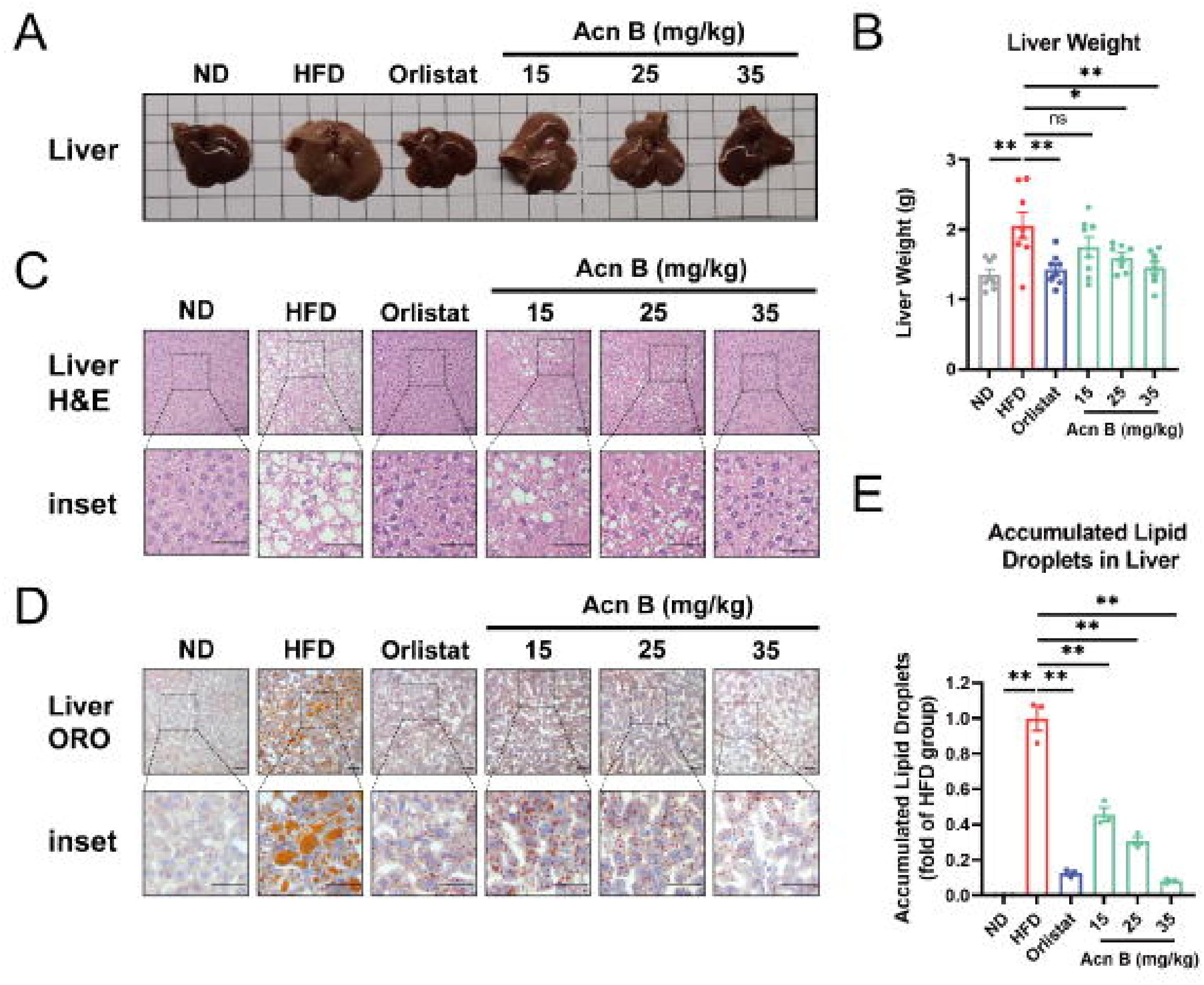
Arthrocolin B ameliorates hepatic steatosis. (A) Representative photographs of the livers. (B) Liver weight in each group (n = 8 mice per group). (C) Representative hematoxylin and eosin (H&E)-stained liver sections. (D) Representative Oil Red O-stained liver sections. (E) Quantification of the relative area occupied by lipid droplets in liver sections (n = 3 independent biological replicates). Scale bars = 50 μm. Data are presented as the mean ± SEM. \**p* < 0.05 and \*\**p* < 0.01 between the indicated groups; ns, not significant.

### 3.5 Arthrocolin B attenuates lipid accumulation in mature adipocytes

The effects of arthrocolin B on reducing adipose tissue mass and adipocyte size, as well as improving hepatic steatosis, suggest its role in regulating lipid metabolism. To test this hypothesis, 3T3 – L1 preadipocytes were differentiated into mature adipocytes using chemical reagents and subsequently treated with arthrocolin B for 48 hours to assess alterations in intracellular lipids (Figure 5A). Following 7 days of differentiation, numerous lipid droplets appeared in the cells, as shown by Oil Red O staining, confirming the successful generation of mature adipocytes. After 48 hours of arthrocolin B treatment, intracellular lipid droplets diminished significantly in a dose–dependent manner compared with those in the vehicle group (Figure 5C, D). CCK–8 assays showed that these concentrations of arthrocolin B exerted no cytotoxicity (Figure 5B). Furthermore, as the primary component of adipocyte lipid droplets, intracellular triglyceride (TG) content was also notably reduced following arthrocolin B treatment (Figure 5E). Triglyceride hydrolysis generates free fatty acids and glycerol; thus, we investigated whether the decrease in intracellular triglyceride caused by arthrocolin B treatment resulted from enhanced triglyceride hydrolysis. To verify this assumption, extracellular non – esterified free fatty acid (NEFA) and glycerol levels were measured using specific assay kits. As expected, extracellular NEFA and glycerol levels were significantly elevated following arthrocolin B treatment. In summary, these results suggest that arthrocolin B may promote lipolysis.

**Figure 5.**
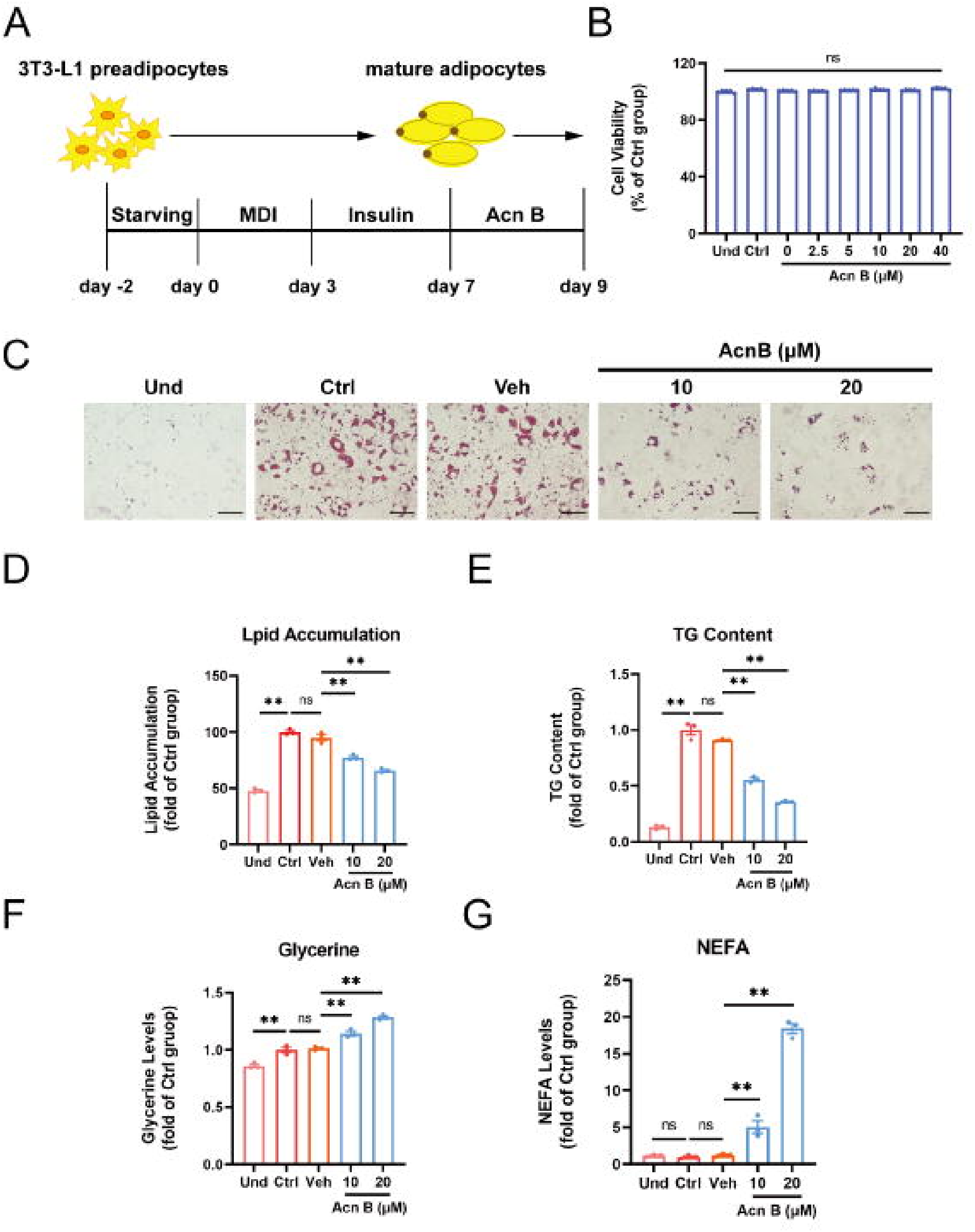
Arthrocolin B reduces lipid accumulation in mature adipocytes. (A) Schematic of 3T3-L1 preadipocyte differentiation and treatment. Mature adipocytes were treated with arthrocolin B (10 or 20 μM) for 48 h and collected on day 9 for analysis. (B) Viability of mature adipocytes treated with arthrocolin B for 48 h, measured using the Cell Counting Kit-8 (CCK-8) assay. (C) Representative Oil Red O-stained images of cells treated with arthrocolin B at the indicated concentrations for 48 h. Scale bar = 50 μm. (D) Quantification of Oil Red O staining, normalized to the control. (E) Intracellular triglyceride (TG) levels. (F, G) Non-esterified fatty acid (NEFA) and glycerol levels, respectively, in the culture supernatant. Assays were performed using commercial kits. Und, undifferentiated cells; Ctrl, differentiated cells without treatment; Veh, differentiated cells treated with vehicle (DMSO); Acn B, arthrocolin B. Data are presented as the mean ± SEM (n = 3 independent biological replicates). \**p* < 0.05 and \*\**p* < 0.01 between the indicated groups; ns, not significant.

### 3.6 Arthrocolin B reprograms adipocyte lipid metabolism by activating AMPK

Intracellular triglyceride hydrolysis is sequentially mediated by the key lipolytic enzymes ATGL, HSL, and MGL, generating free fatty acids and glycerol. To investigate the effect of arthrocolin B on lipolysis and elucidate the underlying mechanism, the expression of ATGL in epididymal white adipose tissue (eWAT) were firstly examined. As shown in Figure 6A and B, arthrocolin B or orlistat treatment significantly increased ATGL protein expression in eWAT. Consistent results were observed in mature adipocytes treated with arthrocolin B for 48 h (Figure 6 D and E). Additionally, the mRNA level of *Mgl*, another key enzyme involved in lipolysis catalysis, was also elevated in arthrocolin B – treated mature adipocytes (Figure 6G). In contrast, arthrocolin B treatment markedly reduced the mRNA levels of major lipid homeostasis regulator, Plin1, in mature adipocytes (Figure 6H). These results suggest that arthrocolin B could increase basal lipolysis.

**Figure 6.**
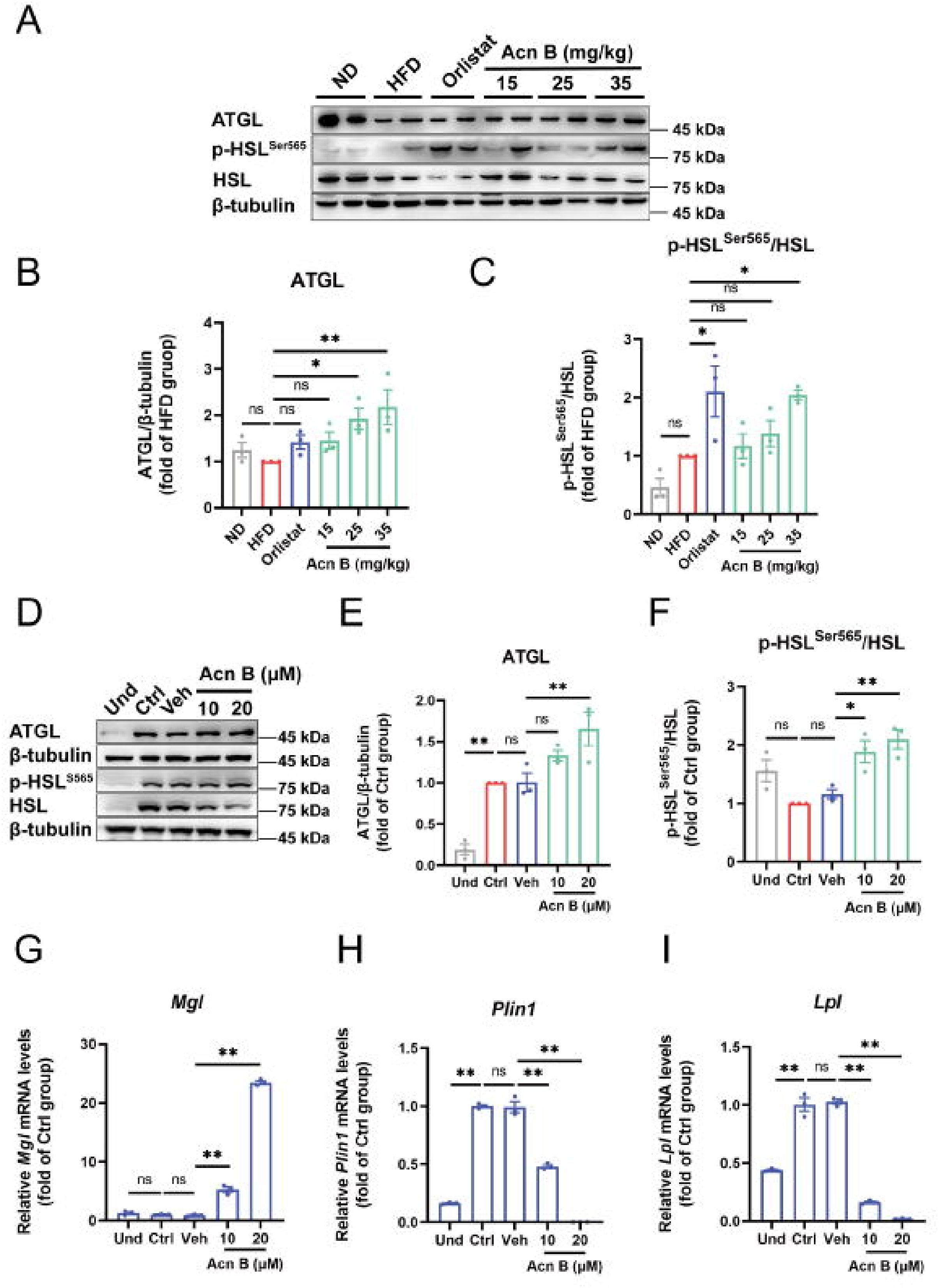
Arthrocolin B promotes lipolysis in mature adipocytes. (A) Representative immunoblots of ATGL, HSL, and HSL phosphorylated at Ser565 (p-HSL^Ser565^) in epididymal white adipose tissue (eWAT). (B, C) Densitometric quantification of the protein bands in panel A and the p-HSL^Ser565^/HSL ratio, respectively. (D) Representative immunoblots of ATGL, HSL, and p-HSL^Ser565^ in mature adipocytes treated with arthrocolin B for 48 h. (E, F) Densitometric quantification of the protein bands in panel D and the p-HSL^Ser565^/HSL ratio, respectively. (G–I) Relative mRNA expression of *Mgl*, *Plin1*, and *Lpl*, respectively, in mature adipocytes treated with or without arthrocolin B for 48 h, as measured by RT-qPCR. Data are presented as the mean ± SEM from three independent experiments. \**p* < 0.05 and \*\**p* < 0.01 between the indicated groups; ns, not significant.

However, arthrocolin B treatment markedly elevated the phosphorylation of HSL at Ser565 site (p–HSL^Ser565^) in adipose tissue (eWAT) and mature adipocytes, which is known as to suppress excessive hormone–stimulated lipolysis (Figure 6A, C, D, and F). Moreover, arthrocolin B treatment also reduced the mRNA levels of another major lipid homeostasis regulators, *Lpl*, in mature adipocytes, suggesting it can reduce lipid uptake (Figure 6I). Taken together, above results demonstrate that arthrocolin B could reprogram adipocyte lipid metabolism and mainly probably through regulating AMPK, which is as a metabolic "governor" that permits basal lipolysis (via ATGL) while preventing energy–draining, excessive stimulated lipolysis (via HSL inhibition).

To ascertain this hypothesis, the phosphorylation of AMPK and its upstream kinase LKB1 were examined in mature adipocytes treated with arthrocolin B for 48 h. The results showed that LKB1 Ser428 site and AMPK Thr172 site phosphorylation were significantly promoted by 20 μM arthrocolin B treatment compared to the vehicle group (Figure 7). Collectively, all the above findings demonstrate that arthrocolin B could reprogram adipocyte lipid metabolism towards lipid lipolysis through activating AMPK.

**Figure 7.**
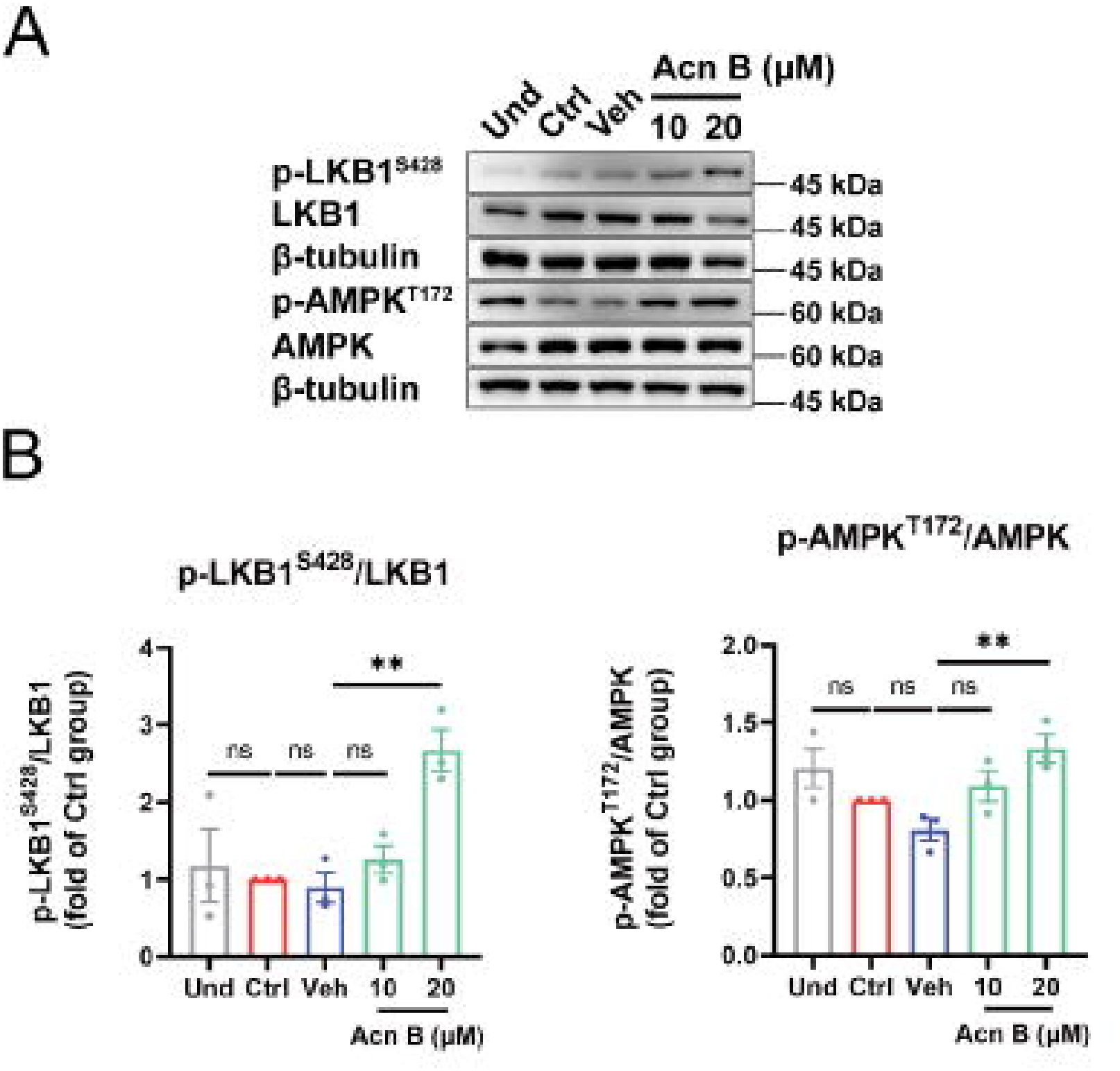
Arthrocolin B activates LKB1–AMPK signaling in mature adipocytes. (A) Representative immunoblots of LKB1, phosphorylated LKB1 (p-LKB1^Ser428^), AMPK, and phosphorylated AMPK (p-AMPK^Thr172^). (B) Densitometric quantification of the protein bands shown in panel A. Data are presented as the mean ± SEM from three independent experiments. \**p* < 0.05 and \*\**p* < 0.01 between the indicated groups; ns, not significant.

### 3.7 Arthrocolin B stimulates mitochondrial fatty acid β–Oxidation

Given the positive role of arthrocolin B in lipolysis and regulation of CPT1A in the mature adipocyte differientation in the previous study [24], it suggests that arthrocolin B treatment may affect mitochondrial fatty acid β–Oxidation, which is the central catabolic arm of lipid metabolism and converts the chemical energy stored in lipids into usable cellular energy. To confirm this hypothesis, the protein expression of master transcriptional regulator PPARα, β – oxidation enzyme CPT1A, and nuclear receptors PGC – 1α, involved in mitochondrial fatty acid β – Oxidation in mature adipocytes or eWAT treated with arthrocolin B were measured. As expected, arthrocolin B treatment significantly increased the expression of PPARα, CPT1A, and PGC–1α in both of mature adipocytes and eWAT (Figure 8A–H). Additionally, it also apparently increased the intracellular ATP level (Figure 8I). Moreover, arthrocolin B turnovers the increase of *Acsl1* gene expression in mature adipocytes (Figure 8J), consequently preventing excessive free fatty acids from being re– esterified into triglycerides and directing them toward oxidation rather than synthesis pathways.

**Figure 8.**
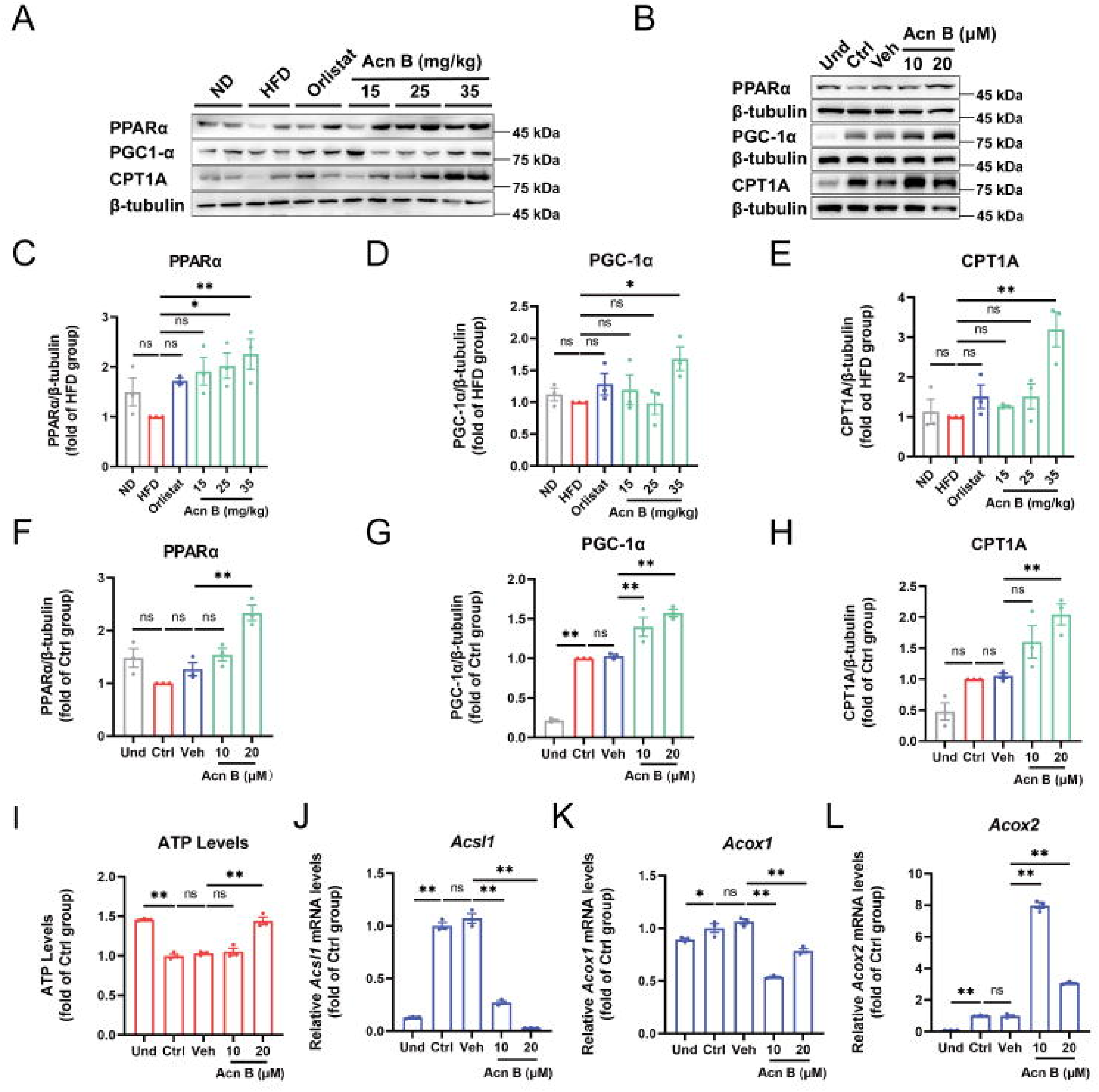
Arthrocolin B enhances the expression of proteins associated with mitochondrial fatty acid β-oxidation. (A, B) Representative immunoblots of PPARα, PGC-1α, and CPT1A in eWAT and mature adipocytes, respectively. (C–H) Densitometric quantification of the protein bands shown in panels A and B, respectively. (I) Intracellular ATP levels in mature adipocytes treated with or without arthrocolin B for 48 h, measured using an ATP assay kit. (J–L) Relative mRNA expression of *Acsl1*, *Acox1*, and *Acox2*, respectively, in mature adipocytes treated with or without arthrocolin B for 48 h, as measured by RT-qPCR. Data are presented as the mean ± SEM from three independent experiments. \**p* < 0.05 and \*\**p* < 0.01 between the indicated groups; ns, not significant.

Furthermore, we also detected the expression of another rate– limiting enzyme, Acox, for catalyzing the fatty acid β–Oxidation in peroxisome. As shown in Figure 8I and J, *Acox2* was upregulated while *Acox1* was downregulated in mature adipocytes after arthrocolin B treatment, suggesting that arthrocolin B may preferentially directs long – chain fatty acids to mitochondrial β – oxidation while enhancing peroxisomal pathways for bile acid synthesis. In summary, the above results demonstrated that arthrocolin B could promote intracellular stored lipids lysis, generating energy by enhancing fatty acid β–Oxidation.

## 4. Discussion

The global prevalence of obesity and its associated metabolic sequelae continue to rise, necessitating the development of safe and efficacious therapeutic agents. In this study, we demonstrate for the first time that oral administration of arthrocolin B significantly attenuates HFD-induced weight gain in mice, with a high-dose regimen (35 mg/kg) producing effects comparable to the clinically approved anti-obesity drug orlistat. Importantly, this weight-reducing effect was achieved without suppression of food or water intake, indicating that arthrocolin B does not exert its benefits through appetite restriction but rather through direct modulation of peripheral energy metabolism. Concordantly, arthrocolin B dose-dependently lowered serum triglycerides, total cholesterol, and LDL-cholesterol while concomitantly improving glucose homeostasis and insulin sensitivity, as evidenced by enhanced performance in both glucose and insulin tolerance tests. These collective data establish arthrocolin B as a potent in vivo anti-obesogenic and insulin-sensitizing agent.

The reduction in body weight was mirrored by profound remodeling of adipose tissue depots. Arthrocolin B decreased the mass of both subcutaneous (iWAT) and visceral (eWAT, mWAT, pWAT) fat pads and markedly reduced adipocyte size. These *in vivo* observations complement our previous finding that arthrocolin B impairs adipogenesis by arresting the MCE phase in preadipocytes [24]. By constraining both the formation of new adipocytes and the hypertrophy of existing ones, arthrocolin B effectively curtails WAT expansion. Beyond adipose tissue, obesity is frequently complicated by NAFLD, characterized by excessive hepatic lipid deposition and steatohepatitis. Our histological analyses revealed that arthrocolin B markedly alleviated HFD-induced hepatic steatosis, reducing liver weight, macrovesicular vacuolation, inflammatory infiltration, and lipid droplet accumulation. The amelioration of hepatic steatosis likely reflects a combination of reduced FFA influx from adipose tissue, improved systemic insulin action, and direct hepatic lipid-lowering effects, positioning arthrocolin B as a potential therapeutic candidate for NAFLD.

To dissect the cellular mechanisms underlying these phenotypic improvements, we turned to mature 3T3-L1 adipocytes. Arthrocolin B significantly diminished intracellular lipid droplet accumulation and triglyceride content without exerting cytotoxicity. Notably, extracellular levels of non-esterified fatty acids (NEFA) and glycerol were elevated following treatment, indicating enhanced lipolytic flux. Intracellular triglyceride hydrolysis is sequentially catalyzed by ATGL, HSL, and monoacylglycerol lipase (MGL). We found that arthrocolin B upregulated ATGL protein expression in both eWAT and mature adipocytes and increased *Mgl* mRNA levels, while concurrently downregulating Plin1, a lipid droplet coating protein that shields triglycerides from lipolytic attack [25]. These changes are consistent with increased basal lipolysis. However, arthrocolin B also elevated the inhibitory phosphorylation of HSL at Ser565 (p-HSL^Ser565^), a modification known to suppress excessive, energy-draining hormone-stimulated lipolysis [26]. Furthermore, Lpl mRNA was reduced, suggesting diminished lipid uptake. Taken together, these findings indicate that arthrocolin B does not merely stimulate uncontrolled lipolysis; rather, it reprograms adipocyte lipid metabolism toward controlled basal lipolysis and reduced lipid storage.

A central mechanistic insight of this study is the identification of the LKB1– AMPK axis as a key mediator of arthrocolin B action. We observed significant increases in LKB1 phosphorylation at Ser428 and AMPK phosphorylation at Thr172 in mature adipocytes treated with arthrocolin B. As a metabolic “governor,” activated AMPK permits energy-generating basal lipolysis (via ATGL) while preventing excessive catabolism that could lead to ectopic lipid deposition and lipotoxicity (via HSL inhibition) [12–14]. This dual regulatory capacity likely explains the favorable metabolic phenotype observed *in vivo*: efficient lipid mobilization without the deleterious consequences of unrestrained lipolysis.

Beyond lipolysis, AMPK activation is well known to stimulate mitochondrial biogenesis and fatty acid oxidation [27]. In agreement with this, arthrocolin B robustly upregulated the expression of peroxisome proliferator-activated receptor α (PPARα), peroxisome proliferator-activated receptor γ coactivator-1α (PGC-1α), and CPT1A in both mature adipocytes and eWAT. These transcriptional and enzymatic adaptations promote the shuttling of long-chain fatty acids into mitochondria for β-oxidation, a notion supported by the increased intracellular ATP levels observed upon arthrocolin B treatment. Interestingly, arthrocolin B downregulated Acsl1, an enzyme that channels FFAs toward re-esterification and triglyceride resynthesis [28], thereby favoring oxidative disposal over storage. With respect to peroxisomal oxidation, the reciprocal regulation of Acox1 (downregulated) and Acox2 (upregulated) suggests that arthrocolin B may preferentially direct long-chain fatty acids toward mitochondrial β-oxidation while enhancing peroxisomal pathways involved in bile acid synthesis [29]. This nuanced metabolic rewiring underscores the compound’s ability to coordinate multiple catabolic programs.

In the present study, arthrocolin B and orlistat both attenuated high – fat diet–induced weight gain and hepatic steatosis, and high–dose arthrocolin B produced effects described as comparable to orlistat for these outcomes. However, the two agents appear to act through different primary mechanisms. Orlistat acts locally in the gastrointestinal lumen by inhibiting gastric and pancreatic lipases, thereby reducing dietary triglyceride digestion and absorption; at the recommended human dose, it reduces fat absorption by approximately 30% [30]. Its clinical weight–loss effect is therefore linked to reduced caloric absorption, with longer–term benefits shown when it is used alongside lifestyle intervention [31]. By contrast, our findings suggest that arthrocolin B acts on lipid handling within adipose tissue: it reduced lipid accumulation in mature adipocytes while increasing extracellular NEFA and glycerol, and was associated with increased ATGL protein and *Mgl* mRNA, reduced *Plin1* and *Lpl* expression, and increased phosphorylation of AMPK and its upstream kinase LKB1. Arthrocolin B also increased PPARα, PGC–1α, and CPT1A expression, consistent with enhanced fatty–acid oxidation. Thus, the present data support a model in which arthrocolin B promotes adipocyte lipid mobilization and oxidative disposal, whereas orlistat reduces the entry of dietary fat into the body.

These mechanistic distinctions should be interpreted cautiously. Although orlistat also increased ATGL protein in eWAT in our study, we did not establish that this response was mediated by AMPK or determine whether it contributed to orlistat’s weight effect. Moreover, the comparison was made in a 30 – day mouse experiment using different treatment doses; the similar outcomes observed here do not establish equivalent efficacy, a shared mechanism, or comparable clinical benefit. Further work, including direct pathway perturbation and pharmacokinetic studies of arthrocolin B, will be needed to clarify how much its effects depend on adipocyte AMPK signaling and how these effects compare with orlistat across tissues.

In addition, this study has several other limitations that warrant consideration. First, our *in vivo* experiments were conducted exclusively in male C57BL/6J mice; future studies should assess whether sex-specific differences modulate the response to arthrocolin B. Second, the treatment duration was 30 days, and longer-term studies are needed to evaluate sustained efficacy, potential tachyphylaxis, and safety. Third, although we focused on adipocyte-autonomous mechanisms, the contribution of extra-adipose tissues (e.g., liver, skeletal muscle, hypothalamus) and the gut microbiota—particularly relevant given the bacterial biosynthetic origin of arthrocolins—remains to be explored. Finally, the pharmacokinetic profile and bioavailability of arthrocolin B *in vivo* require detailed characterization to facilitate clinical translation.

In conclusion, the present study reveals that arthrocolin B, a semi-synthetic xanthene compound, exerts potent anti-obesity and metabolic-protective effects in HFD-fed mice. These benefits are mediated, at least in part, through AMPK-dependent reprogramming of adipocyte lipid metabolism, encompassing enhanced basal lipolysis, suppressed lipid uptake, and augmented mitochondrial fatty acid β-oxidation. By addressing the *in vivo* efficacy and mechanistic gaps identified in our previous work [24], these findings position arthrocolin B as a promising lead compound for the pharmacological management of obesity, insulin resistance, and NAFLD. Future investigations should aim to elucidate its full tissue-specific actions and advance its preclinical development.

## Acknowledgements

This research was funded by the National Natural Science Foundation of China (grant Nos. 82360714, 82260707), Yunnan Province Science and Technology Department & Yunnan University Joint Fund Project (202601BF070001– 002), Open Project of State Key Laboratory of Phytochemistry and Natural Medicines (P2026–KF03), the Young Talents of Yunnan Talent Support Plan Project (grant Nos. XDYC–QNRC–2023–0253) and the Yunnan Fundamental Research Projects (grant Nos. 202401AT070449).

