## Supplementary Materials for "Arthrocolin B alleviates obesity by enhancing AMPK mediated lipolysis and fatty acid β–oxidation"

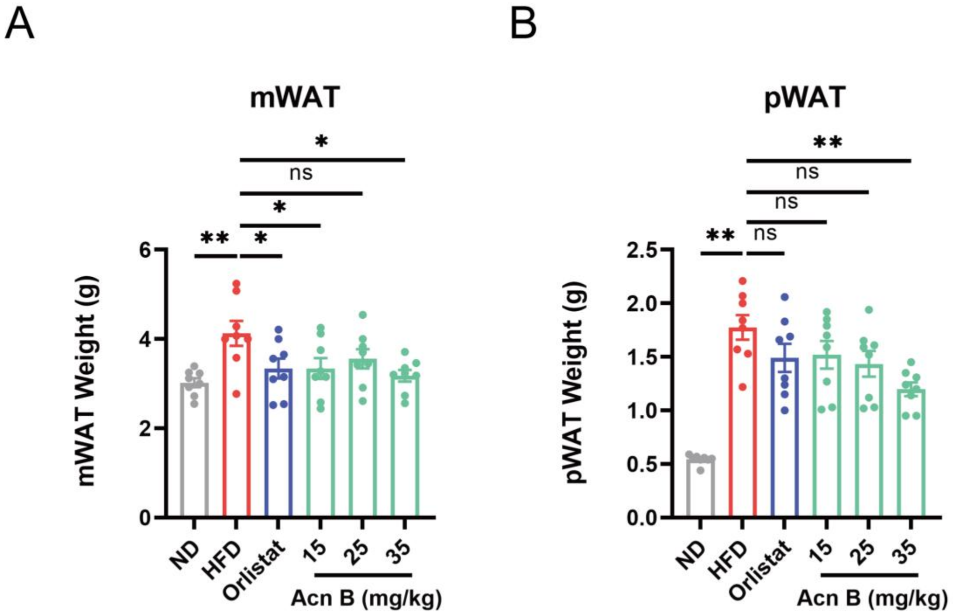


**Supplementary Figure 1. Arthrocolin B reduces mesenteric and perirenal white adipose tissue weights in HFD-induced obese mice.** Weights of (A) mesenteric white adipose tissue (mWAT) and (B) perirenal white adipose tissue (pWAT) in each group. Data are presented as the mean ± SEM ($n = 8$ mice per group). *$p < 0.05$ and **$p < 0.01$ between the indicated groups; ns, not significant.
